# Pyntegrate: a scalable Python framework for integrated RNA-seq, ChIP-seq and ATAC-seq analysis

**DOI:** 10.64898/2026.12.18.775207

**Authors:** Salvador Gómez Martínez, Gerardo Fructuoso Vidal-Aragón, Jaime Álvarez-Benayas, Víctor Javier Sánchez-Arévalo Lobo

**Affiliations:** Department of the Higher School of Computer Science, Nebrija ARIES Research Group, Universidad Antonio de Nebrija, Madrid, Spain; Grupo de Oncología Molecular, Instituto de Investigaciones Biosanitarias, Facultad de Ciencias Experimentales, Universidad Francisco de Vitoria (UFV), 28223 Pozuelo de Alarcón, Madrid, Spain; Grupo de Oncología Cutánea, Servicio de Anatomía Patológica, Hospital Universitario 12 de Octubre, Instituto de Investigación Sanitaria Hospital 12 de Octubre (imas12), Avenida de Córdoba s/n, 28041 Madrid, Spain

**Keywords:** multi-omics, ChIP-seq, ATAC-seq, RNA-seq, Python, software, data integration, FACT

## Abstract

**Motivation:** Joint analysis of RNA-seq, ChIP-seq and ATAC-seq is essential for understanding transcriptional regulation, yet heterogeneous file formats, resolutions and the scale of modern data hinder integration, and early integrative tools were built for the data volumes of the early 2010s.

**Results:** We present Pyntegrate, an open-source Python framework that ingests the three assays through a single API and produces publication-ready cross-omic visualisations. Interval-based signal matrices backed by memory-mapped NumPy arrays enable out-of-core computation, and aggregation is parallelised across millions of genomic regions. When we re-analysed the human multi-omic dataset of Kolundzic et al. (GEO GSE98758), with the ATAC-seq reprocessed using the nf-core/atacseq pipeline, Pyntegrate reproduced every principal finding of the original study and, with one integration call, exposed loci responding across all three layers (*SERPINE1*, *F3*, *CYR61*, *TERT*, *RPSAP52* and *NEAT1*). On a standard eight-core workstation, workflows that previously required hours completed in minutes, and matrices exceeding available RAM were handled out-of-core.

## 1 Introduction

High-throughput sequencing has inaugurated an era of multi-omic genomics in which diverse datasets capture complementary layers of gene regulation. RNA-seq quantifies transcript abundance, ChIP-seq maps protein-DNA interactions, and ATAC-seq profiles chromatin accessibility. Together, these modalities offer a systems-level view of transcriptional regulation. Their practical utility, however, is limited by data heterogeneity. Disparate file formats, differing genomic resolutions and the sheer scale of modern data create significant barriers to seamless analysis.

Early tools such as metaseq (Dale RK, Matzat, and Lei 2014) pioneered the integration of genomic data within Python, but their architectures date from the computational constraints of the early 2010s. Today’s studies routinely involve terabytes of data and complex downstream statistical modelling. Legacy tools largely lack efficient parallelisation, memory-mapped arrays and scalable caching, assay-specific suites such as deepTools (Ramírez *et al*. 2016) cover individual layers rather than native three-omic integration, and few options integrate natively with the modern scientific Python ecosystem.

To bridge this gap, we developed Pyntegrate, a Python framework that builds on the foundational concepts of metaseq while incorporating contemporary software-engineering practices for scalable, reproducible and interactive genomics. Pyntegrate offers a unified, high-level API for (i) ingesting and harmonising data from standard genomic formats (BAM, bigWig, BED and tabular expression matrices); (ii) constructing interval-based signal matrices backed by memory-mapped NumPy arrays for efficient out-of-core computation; (iii) performing parallelised aggregation, normalisation and statistical summarisation across millions of genomic regions using a configurable number of worker processes; and (iv) generating publication-ready visualisations, including rank-ordered heatmaps, meta-gene profiles, dual-axis cross-omics overlays, decile-based distribution plots, violin and volcano plots, and circos-style multi-omic circplots, all within a single Python environment. Designed for modularity, Pyntegrate integrates with custom statistical models, machine-learning pipelines and external plotting libraries while maintaining high-performance data access under the hood.

To validate the framework, we used publicly available human datasets (Kolundzic *et al*. 2018), which combined ChIP-seq for the FACT histone chaperone subunits SSRP1 and SUPT16H with RNA-seq and ATAC-seq after siRNA-mediated depletion of each subunit in human fibroblasts. FACT (FAcilitates Chromatin Transcription) is a conserved heterodimeric histone chaperone that enables transcription through nucleosomes without their permanent loss while also constraining promoter-proximal polymerase pausing and nucleosome-depleted region integrity (Mason and Struhl 2003, Tettey *et al*. 2019, Jeronimo and Robert 2022, Klein *et al*. 2023, Žumer *et al*. 2024), its depletion therefore produces bidirectional rather than uniform effects (Kolundzic *et al*. 2018, Mylonas and Tessarz 2018, Goswami *et al*. 2022), making the dataset a demanding test case for an integration framework. In human fibroblasts, the FACT complex acts as a barrier to cell fate transitions (Kolundzic *et al*. 2018), its levels fall upon induced senescence or differentiation (Safina *et al*. 2013), and curaxin treatment traps it on chromatin (Nesher *et al*. 2018) to induce anti-inflammatory responses (Wang *et al*. 2022, Luzhin *et al*. 2023). In this work we (i) validate Pyntegrate by reproducing the principal analyses of the original study, (ii) benchmark its scalability on commodity hardware, and (iii) use single-call integration of the three omic layers to expose relationships that the original analysis did not report, showing how the framework shortens the path from public data to testable hypotheses.

## 2 Materials and Methods

### Data sources

All datasets used to benchmark Pyntegrate come from the human-cell experiments of Kolundzic et al. (Kolundzic *et al*. 2018) (GEO accession GSE98758). We used the RNA-seq (TPM) and ChIP-seq (library- and input-normalised bigWig) tracks directly as provided by the authors, and we re-processed the ATAC-seq raw paired-end FASTQ files in-house as described below. We used only the human data and excluded all C. elegans analyses of the original study.

### ChIP-seq processing

We downloaded from GEO (GSE98758) the library- and input-normalised bigWig files of processed ChIP-seq reads aligned to the hg19 reference for the SSRP1, SUPT16H and mock (irrelevant antibody) conditions. We merged forward and reverse strand signals condition-wise with deepTools2 v3.5.6 bigwigCompare (Ramírez *et al*. 2016) using the add operation, and we calculated Log2 IP/Input ratios with bigwigCompare log2 using the options -skipZeroOverZero and a pseudocount of 1.

### ATAC-seq re-processing with nf-core/atacseq

We downloaded paired-end ATAC-seq reads for all replicates of the control, SSRP1 and SUPT16H conditions from GSE98758. Because the ATAC-seq analysis pipeline described in the original study relied on legacy software that could no longer be reliably reproduced, we re-processed the raw reads with the standard nf-core/atacseq pipeline (v2.1.2) (Ewels *et al*. 2020) on the GRCh37/hg19 genome, ensuring compatibility with the hg19-based ChIP-seq data. In brief, we assessed read quality with MultiQC, merged replicates per condition and aligned reads with Bowtie2 (Langmead and Salzberg 2012) using read_length = 75. The MERGED_REPLICATE_BAM_TO_BIGWIG subtask generated condition-specific bigWig files, retaining only properly paired reads and normalising to 1,000,000 mapped pairs. We called peaks on merged condition BAMs with MACS2 in BAMPE mode with -keep-dup all -nomodel -broad -broad-cutoff 0.1 -bdg -SPMR and a gsize equal to the effective human genome size, and we generated consensus peaks across conditions with Bedtools v2.31.1 mergeBed (Quinlan and Hall 2010).

We generated a count table on consensus peaks per sample using Subread featureCounts (Liao, Smyth, and Shi 2014) with -F SAF -O -fracOverlap 0.2 -p -T 6 -s 0, and we computed differential accessibility between each FACT knockdown condition and the control with DESeq2 v1.49.3 (Love, Huber, and Anders 2014) in R v4.5.1 using the design formula ∼condition, applying default normalisation, dispersion estimation and a Wald test. Differential peaks at FDR 0.01 were compared directly against the equivalent peak set reported in the original publication.

### Expression quantification and gene-level integration

We obtained gene-level, library-normalised transcripts per million (TPM) counts for GRCh38 from the normalised count matrix associated with GEO series GSE98758. Annotation Release 109.20190905 for Homo sapiens was used to map NCBI GeneIDs to Ensembl identifiers and to retrieve per-gene metadata (symbol, description, gene biotype, genomic coordinates and GO terms). We computed the mean TPM per condition as the arithmetic mean of the three replicates. A custom Python script (pandas v2.3.1) integrated gene-level FACT classification, ATAC-seq promoter accessibility and expression estimates, retaining 55,656 genes uniquely present across datasets and finally 24,686 genes with a consistent hg38-hg19 mapping; unmatched entries were predominantly non-coding or pseudogene classes (pseudogene, lincRNA, antisense and miRNA).

We removed unannotated genes, repeated gene identifiers, genes for which all samples had zero counts, genes flagged by DESeq2 as extreme count outliers in any of the three omics layers (ChIP, ATAC and RNA), and genes lacking condition transcript quantification in the original study, yielding a high-confidence set of n = 21,489 genes.

### Annotations

We produced genome annotations from Gencode Human hg19 version 19 and, where needed, Mouse mm9 version M1 and mm10 version M25 using the gffutils (Dale R 2020) v0.12 create_db function within the same conda environment.

### Promoter intervals and FACT-high/FACT-low classification

As in the original publication, we defined promoters as strand-aware 2 kb windows (500 bp upstream and 1,500 bp downstream of the Gencode v19 TSS), excluding mitochondrial genes, using Bedtools slop while respecting chromosome sizes. We applied featureCounts (parameters as above, plus -f) to these intervals to obtain per-sample promoter count matrices, which we analysed with DESeq2 using the same ∼condition design to yield log2 fold changes and adjusted p-values for SSRP1 and SUPT16H versus control at promoter level.

We defined the FACT-high and FACT-low gene classes following the original publication (Table S4 (Kolundzic *et al*. 2018)). In brief, genes were classified as FACT-high if they simultaneously had a positive condition-specific ChIP log2 fold change, a non-missing adjusted ChIP p-value below 0.1, and a non-missing RNA-seq adjusted p-value (used as a proxy for detectable expression). The union of the SSRP1 and SUPT16H condition-specific high sets defined the shared FACT-high class. Similarly, for each subunit independently we obtained genes with a non-missing adjusted ChIP p-value above 0.1 and a non-missing RNA-seq adjusted p-value and the intersection of the two subunit sets defined the shared FACT-low class. This yielded 5,929 high and 2,602 low FACT genes after data cleaning (removal of duplicated genes, genes present in RNA-seq but absent from the signal dataset and entries with NaN gene IDs). For comparison, Kolundzic et al. (Kolundzic *et al*. 2018) report 6,337 high and 2,959 low genes, demonstrating close agreement despite the use of updated genome annotations.

### Pyntegrate implementation and runtime environment

We implemented Pyntegrate in Python 3.11 and limited its dependencies to widely used scientific-Python packages (NumPy, pandas, matplotlib, scipy, pysam, pyBigWig and gffutils). Pyntegrate stores all signal matrices as memory-mapped NumPy arrays on disk, so aggregation over millions of genomic intervals proceeds out-of-core and remains feasible when matrices exceed available RAM, and it parallelises matrix construction and aggregation across a configurable number of worker processes. A single high-level API layer plotting on top of these matrices, so a meta-gene profile, a rank-ordered heatmap and a circos-style circplot are each one call away from the same interval matrix. We executed all analyses of this study inside a conda-managed environment containing the versions listed above, and the scripts driving each figure accompany the source code (see Software availability).

## 3 Results

### Pyntegrate reproduces the published FACT results from heterogeneous public data

We first asked whether Pyntegrate could reproduce the published FACT profiles directly from the study’s public data files. It ingested the heterogeneous inputs (BED peak files, bigWig signal tracks and tabular expression matrices) with no intermediate conversion. Pyntegrate’s scaled meta-gene module compresses every gene to a common TSS-TES frame, so signal across all 57,820 GENCODE v19 genes could be aggregated in a single pass (Figure 1A). Both subunits peaked immediately downstream of the TSS and decayed to baseline beyond the TES, reproducing supplementary Figure S6A of Kolundzic et al. (Kolundzic *et al*. 2018). Promoter-proximal binding of the two subunits correlated across 6,560 promoters (Pearson R = 0.76) (**Figure 1B**), and so did their expression responses to depletion (R = 0.74) (**Figure 1C**). These correlations reproduce Figures 6B and 6C of the original study and support the conclusion that the two subunits act as a single functional heterodimer whose loss produces a bidirectional transcriptional response.

**Figure 1.**
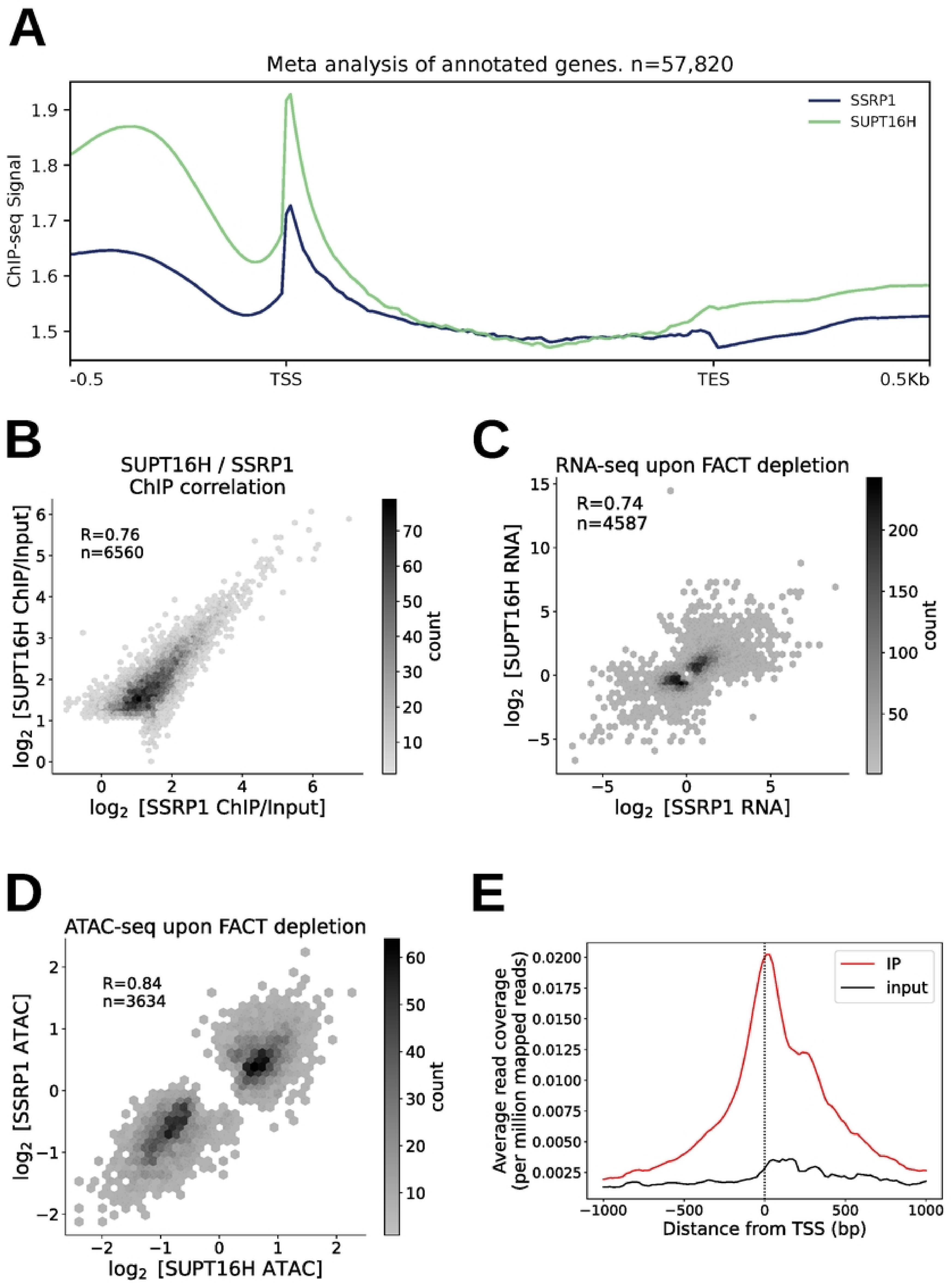
Pyntegrate recapitulates FACT meta-gene profiles and cross-omic concordance. (A) Meta-gene ChIP-seq profiles of SSRP1 and SUPT16H across n = 57,820 annotated GENCODE v19 genes (hg19). (B) Correlation of log2 ChIP/Input levels between the two subunits (R = 0.76; n = 6,560). (C) Correlation of RNA-seq log2 fold changes after SSRP1 and SUPT16H depletion (R = 0.74; n = 4,587). (D) Correlation of ATAC-seq log2 fold changes after depletion of the two subunits (R = 0.84; n = 3,634 peaks at FDR < 0.05). (E) Quality-control IP-versus-input meta-profile on an independent mouse dataset (mm9) centered on the TSS (±1 kb).

Re-processing the accessibility data with the nf-core/atacseq pipeline (Ewels *et al*. 2020) raised the correlation between the SSRP1 and SUPT16H responses from 0.76 to 0.84 (**Figure 1D**). Significantly changing peaks fell from 15,957 to 3,634, an expected consequence of the more conservative peak calling and thresholds (Gontarz *et al*. 2020, Reske, Wilson, and Chandler 2020), the newer pipeline therefore reinforced rather than weakened the central correlation claim of the original work. As an orthogonal control, we computed IP-versus-input meta-profiles on an independent mouse dataset (Sánchez-Arévalo Lobo *et al*. 2018) (**Figure 1E**); the clear enrichment of IP over input illustrates input-based quality control (Landt *et al*. 2012) and the cross-species flexibility of the framework.

### Rank-ordered heatmaps and decile plots link the transcriptional response to the magnitude of the FACT change

We next asked whether promoter FACT occupancy predicts the transcriptional response to FACT depletion. Pyntegrate links gene identifiers to coordinates in both directions, so the expression and occupancy layers cross-reference automatically: sorting the 21,489 filtered genes (Methods) by expression response returned, in one call, rank-ordered heatmaps and meta-profiles for each subunit, both overall and stratified by RNA response category (**Figures 2A and 2B**). Fewer than 5% of genes responded in either condition. The average profile showed a dip just upstream of the TSS, a dominant peak 250–350 bp downstream and a smaller upstream shoulder, consistent with FACT occupying the nucleosomes that flank the nucleosome-depleted region (Žumer *et al*. 2024). Response categories differed in the shape of this profile, not in total binding. The peak-to-dip amplitude decreased from downregulated to unchanged to upregulated genes; the upregulated category showed the highest signal upstream and beyond +700 bp, and the ranking inverted immediately downstream, an arrangement linked to promoter class and transcriptional plasticity (Tirosh and Barkai 2008). Median control abundance follows the same order, however, so we cannot separate profile architecture from starting activity here; occupancy and output remain entangled at high-occupancy regions (Wreczycka *et al*. 2019).

**Figure 2.**
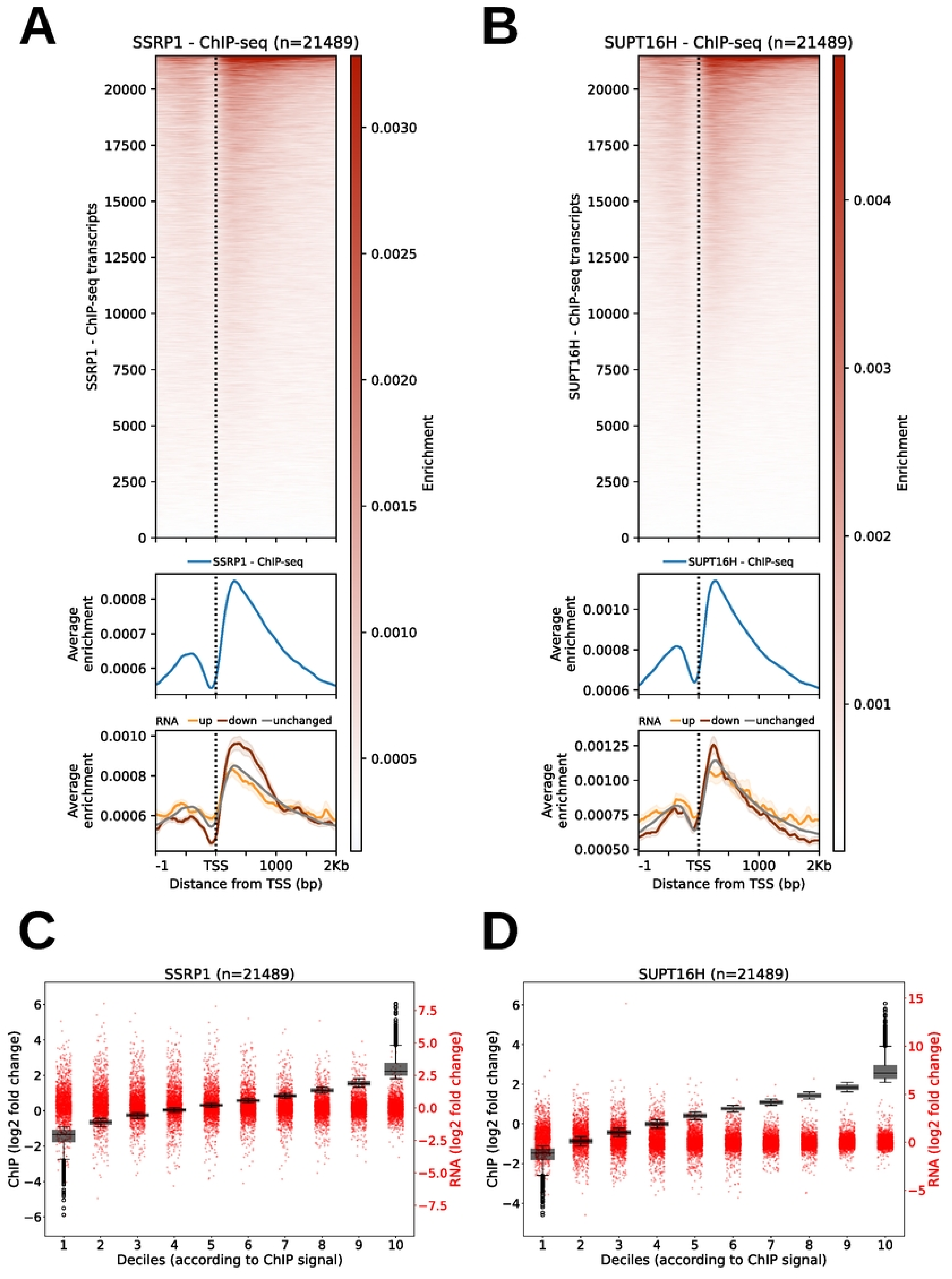
Integration of ChIP-seq occupancy with the transcriptional response. (A, B) Rank-ordered heatmaps of ChIP-seq enrichment around the TSS (−1 kb to +2 kb) for n = 21,489 genes (SSRP1, A; SUPT16H, B), with average enrichment profiles and profiles stratified by RNA response direction (up, down, unchanged; log2 fold change > 1 or < −1 with FDR < 0.05, all remaining genes unchanged). For SSRP1, n = 413 upregulated, n = 476 downregulated and n = 20,600 unchanged; for SUPT16H, n = 360, n = 233 and n = 20,896. The solid line denotes the mean signal across genes within each expression category, whereas the shaded band indicates the confidence interval around this mean. (C, D) Decile plots of ChIP log2 fold change (box, left axis) and RNA log2 fold change (scatter, right axis), genes being binned into deciles of ChIP signal, for SSRP1 (C) and SUPT16H (D).

The decile plots, another view of the same interval matrix, make this limitation explicit (**Figures 2C and 2D**). Expression change stays centred near zero in every decile. The excess of positive change and the wider scatter at low occupancy disappear once analysis is restricted to the 10,816 genes expressed above 1 TPM; both are properties of genes near the detection floor (Goll *et al*. 2023). Promoter FACT level by itself therefore predicts neither the direction nor the variability of the transcriptional response.

### Dual-axis meta-profiles expose the spatial decoupling of FACT occupancy and accessibility

We next asked whether starting FACT occupancy predicts the accessibility response. Sorting promoters by ATAC response (gained, lost or unchanged; joint effect-size and significance criterion) left just four responders per condition among the 21,489 tested, 99.98% of them unchanged (**Figures 3A and 3B**), dropping the significance requirement still kept the responsive set below 0.2%. Accessibility change stayed centred on zero in every occupancy decile **(Supplementary Figure S1A, B)**, and the tighter spread at heavily occupied promoters reflects greater measurement precision, not biology (Love, Huber, and Anders 2014). Requiring a simultaneous change in both layers left a single promoter per subunit (**Supplementary Figure S1C, D**), IDI2-AS1 for SSRP1 and GS1-600G8.5 for SUPT16H. Both are non-coding loci, lowly expressed in cultured fibroblasts (Aguet *et al*. 2020) and functionally characterised only outside fibroblast biology (Endo, Kurisu, and Tani 2025, Shimote *et al*. 2025), the annotation gap typical of long non-coding RNAs (Statello *et al*. 2021).

**Figure 3.**
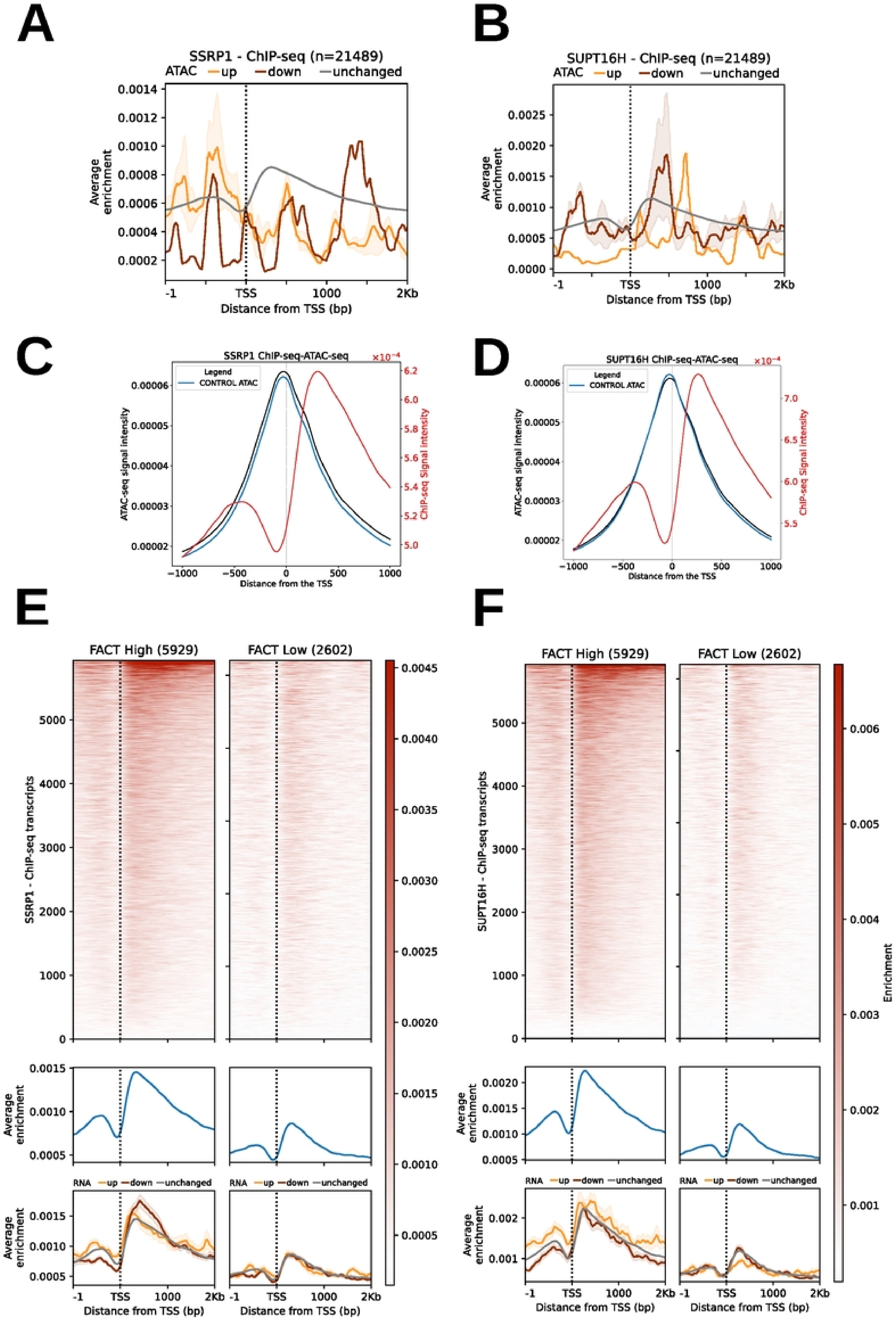
Category- and class-stratified FACT meta-profiles. (A, B) Average ChIP-seq enrichment around the TSS (−1 kb to +2 kb) for genes stratified by the direction of their accessibility change (ATAC up, down or unchanged; log2 fold change > 1 or < −1 with FDR < 0.05, all remaining genes unchanged) after SSRP1 (A) and SUPT16H (B) depletion; n = 21,489. For SSRP1, n = 3 up, n = 1 down and n = 21,485 unchanged; for SUPT16H, n = 1 up, n = 3 down and n = 21,485 unchanged. (C, D) Genome-wide dual-axis meta-profiles of ATAC-seq accessibility (left axis; control in blue, depleted in black) and FACT ChIP-seq signal intensity (red, right axis) around the TSS (±1 kb) for SSRP1 (C) and SUPT16H (D). (E, F) Rank-ordered ChIP-seq heatmaps and average enrichment profiles of FACT-high (n = 5,929) and FACT-low (n = 2,602) genes for SSRP1 (E) and SUPT16H (F), with profiles stratified by RNA response direction (up, down, unchanged). FACT-high, for SSRP1 and SUPT16H respectively: upregulated n = 108, n = 94; downregulated n = 146, n = 64; unchanged n = 5,675, n = 5,771. FACT-low, for SSRP1 and SUPT16H respectively: upregulated n = 45, n = 38; downregulated n = 94, n = 56; unchanged n = 2,463, n = 2,508.

Pyntegrate also overlays two omic layers on independent y-axes around the same intervals, genome-wide or stratified by response category. This dual-axis view shows that control and depleted accessibility tracks are near-superimposable (**Figures 3C and 3D**), accessibility peaks at the TSS, whereas FACT occupancy peaks 300–350 bp downstream. The two signals are thus offset in space, with the bulk of promoter FACT signal lying over the transcribed region rather than the nucleosome-depleted region, consistent with an elongation-associated role (Mason and Struhl 2003, Žumer *et al*. 2024). Promoter accessibility is therefore largely buffered against partial FACT loss, as in supt16h-mutant zebrafish (Espanola *et al*. 2020) and unlike the nucleosome invasion that follows rapid or complete FACT removal (Klein *et al*. 2023, Žumer *et al*. 2024).

### Class-stratified heatmaps and decile plots resolve the FACT-high/FACT-low dichotomy

We next asked whether the FACT-high/FACT-low dichotomy partitions the transcriptional response. We classified genes as FACT-high (n = 5,929) or FACT-low (n = 2,602) as in the original study (Kolundzic *et al*. 2018), our counts fall slightly short of theirs (6,337 and 2,959) because we required quantification in both states simultaneously. Class labels are simply an argument of Pyntegrate’s heatmap and profile functions, so both classes render from the same interval matrix with no extra aggregation pass. Median promoter ChIP signal was at least twofold higher in FACT-high genes, whereas FACT-low genes, despite the name, retained positive but non-significant enrichment for both subunits. Both classes reproduced the same promoter architecture (**Figures 3E and 3F**), the curve was taller in FACT-high, but the shape was identical in FACT-low at reduced amplitude, as in supplementary Figure S6D and Figure 6G of Kolundzic et al. (Kolundzic *et al*. 2018).

The transcriptional response, however, barely differed between classes. The slightly higher responder proportion in FACT-low disappeared once analysis was restricted to genes expressed above 1 TPM, and within every panel the response categories traced the same profile shape with no consistent rank order. What differed was starting activity, upregulated genes started from a low expression base, and after accounting for it the upregulated fraction of responders remained larger in FACT-high (Mantel–Haenszel odds ratio 2.57 for SSRP1 and 3.94 for SUPT16H; p = 0.002 and 0.0003, respectively). The class-level distributions matched (**Figure 4A**, reproducing Figure 6H from Kolundzic et al. (Kolundzic *et al*. 2018)), all four are centred on zero with indistinguishable responder frequencies, yet asymmetric, downregulation predominates in three of the four groups, and only SUPT16H FACT-high responds as often upward as downward (52.2% upregulated). The decile plots tell the same story (**Figures 4B-E**) occupancy rises monotonically across deciles while expression change stays flat and the proportion of significant responders is indistinguishable among them.

**Figure 4.**
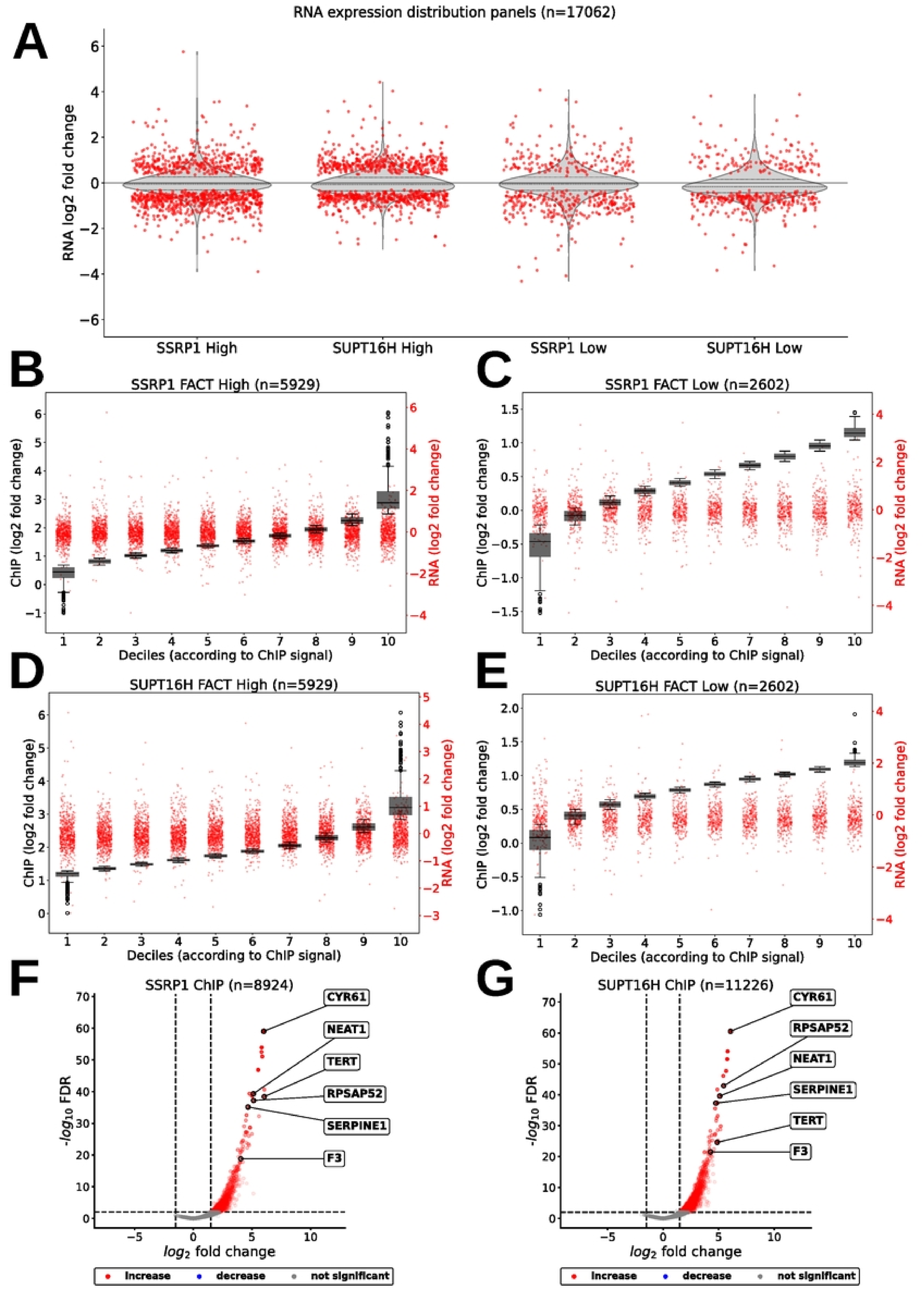
Class-stratified response distributions and decile analysis. (A) Violin plots of RNA log2 fold change, in the order SSRP1 FACT-high, SUPT16H FACT-high, SSRP1 FACT-low and SUPT16H FACT-low, for the shared FACT-high (n = 5,929) and FACT-low (n = 2,602) classes; interior dashed lines mark the quartiles, all four violins share a single y-axis, and red jitter marks genes whose expression changed significantly (FDR < 0.1). (B-E) Decile plots of ChIP log2 fold change (box, left axis) and RNA log2 fold change (scatter, right axis) within each FACT class, promoters being sorted by that panel’s own subunit occupancy: SSRP1 FACT-high (B), SSRP1 FACT-low (C), SUPT16H FACT-high (D) and SUPT16H FACT-low (E). (F, G) Volcano plots of ChIP-seq log2 fold change (depletion versus control) versus −log10(FDR) for SSRP1 (F; n = 8,924 promoters with a differential-occupancy FDR) and SUPT16H (G; n = 11,226). Increased occupancy (red) marks FDR < 0.01 with log2 fold change > 1.5, met by 1,944 and 3,366 promoters respectively. The six transcriptionally responding loci (SERPINE1, F3, CYR61, TERT, RPSAP52 and NEAT1) are labelled.

### Integrated volcano and circos visualisation identifies the loci responding across all three omic layers

We then asked whether the FACT-high/FACT-low division predicts a promoter’s accessibility response. It did not, every promoter in both classes fell in the unchanged ATAC category, and rank-ordered heatmaps were nearly indistinguishable between control and either knockdown in both classes (**Figures 5A-C**, reproducing Figure 6J from Kolundzic et al. (Kolundzic *et al*. 2018)); the class-resolved overlays told the same story **(Supplementary Figure S2)**. Global promoter accessibility is therefore preserved under partial FACT depletion.

**Figure 5.**
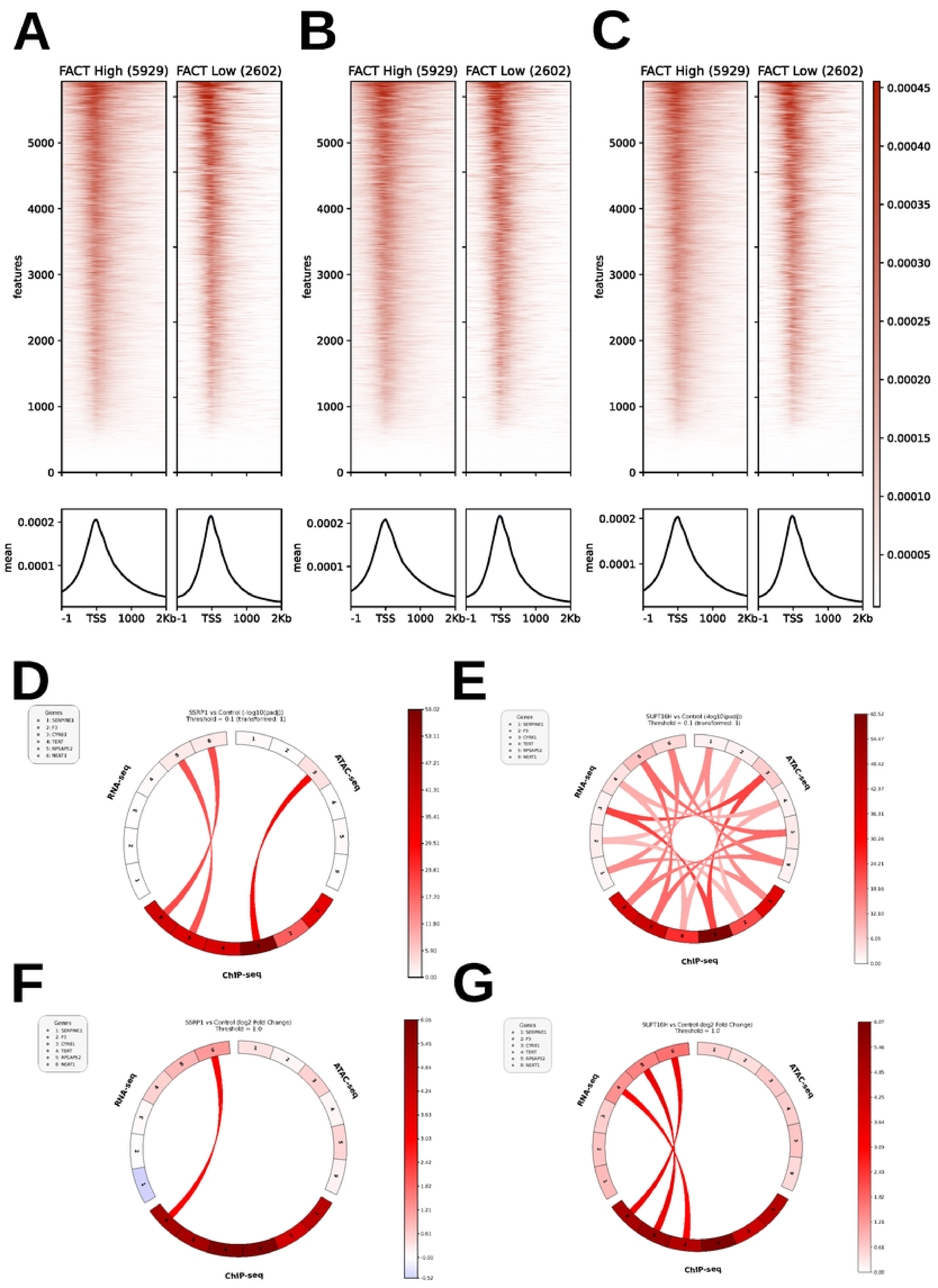
FACT-class accessibility heatmaps and integrated multi-omic circos plots. (A–C) Rank-ordered ATAC-seq heatmaps of raw accessibility signals (−1 kb to +2 kb around the TSS) alongside mean accessibility profiles for FACT-high (n = 5,929) and FACT-low (n = 2,602) classes across control (A), SSRP1 knockdown (B), and SUPT16H knockdown (C) conditions. (D, E) Circos plots displaying −log10(FDR) values for the six shared response genes (SERPINE1, F3, CYR61, TERT, RPSAP52, NEAT1) integrating RNA-seq, ATAC-seq, and ChIP-seq changes with respect to control (numbered gene boxes for each omic) following SSRP1 (D) and SUPT16H (E) depletion. Arcs are drawn between pairs of omics below threshold FDR = 0.1, arc intensity and color map to the mean −log10(FDR) values between linked omics. (F, G) Circos plots configured as in (D, E), displaying the log2(fold-change) with respect to control for each omic data track, arcs thresholded to show only absolute log2FC = 1 or above, arc intensity and colour being the mean log2FC between the linked omics.

Because no promoter in these classes met the effect-size threshold, we ranked by statistical significance alone. Fourteen promoters of the SUPT16H FACT-high class reached significance (FDR < 0.1). Two of them, *GREM1* (encoding the BMP antagonist gremlin-1 (Jin and Cao 2024)) and its divergent antisense partner, gave nearly identical measurements and were counted as one, leaving 13 independent loci. All 13 gained accessibility, the direction expected from the nucleosome loss reported after FACT depletion in other systems (Mylonas and Tessarz 2018, Goswami *et al*. 2022). They were also more heavily FACT-occupied than accessibility-changing promoters outside the FACT classes, showed the same accessibility gain in the SSRP1 contrast, and sat among the most occupied promoters of their class (Figures 4F and 4G), a concentration not noted in the original study.Six of the 13 also gained expression significantly on SUPT16H depletion: *SERPINE1*, *F3*, *CYR61*, *TERT*, *RPSAP52* and *NEAT1* (**Figures 5D-G, Supplementary Tables S1–S4 respectively)**; four responded to SSRP1 depletion as well, so the programme is principally a SUPT16H phenotype. Pyntegrate’s volcano-plot and circos-plot functions rendered these comparisons in single calls, linking each locus across the three omics in one figure. Five of the six carry gene-ontology annotation, and six terms survived Bonferroni correction, positive regulation of angiogenesis, replicative senescence, negative regulation of endothelial cell apoptotic process, positive regulation of interleukin-8 production, positive regulation of inflammatory response and positive regulation of cell migration. Every term also survived permutation controls matched for accessibility coverage and basal expression, so the enrichment is not a property of the best-covered or most highly expressed promoters. A single integrated workflow over heterogeneous public data thus recovered the published behaviour of a chromatin regulator and surfaced a previously unreported response module.

## 4 Discussion

Pyntegrate rebuilt every major human observation of the original study from heterogeneous public inputs, and reprocessing the accessibility layer with a current pipeline raised subunit concordance rather than weakening the original claim, an argument for periodic re-analysis of public data. Analysis cost scales with the intervals actually aggregated rather than with the size of the coverage files, and every visualisation consumes the same interval matrix: the cross-omic analysis of Figure 5 was a change of plotting call rather than a separate project, with a corresponding gain in efficiency. Beyond reproduction, the module finds documented biology of responding loci in all three layers: p53-driven replicative senescence in human fibroblasts (Kortlever, Higgins, and Bernards 2006), coagulation-linked angiogenic and inflammatory signalling (Versteeg, Peppelenbosch, and Spek 2003, Manoharan *et al*. 2024), matricellular induction of fibroblast senescence (Jun and Lau 2010, Kerek *et al*. 2025), stress sensing (McCluggage and Fox 2021), HMGA2-axis cytokine secretion (Oliveira-Mateos *et al*. 2019, Wu *et al*. 2021) and telomere maintenance (Wick, Zubov, and Hagen 1999). FACT already has related roles in the same axis in different cell types and target genes: it activates hypoxic targets with hypoxia-inducible factor 1 (Shen *et al*. 2022, Lyu *et al*. 2024), is anti-inflammatory when curaxins trap it on chromatin (Ding *et al*. 2023, Luzhin *et al*. 2023), and lowering SSRP1 reduces inflammatory output and migration (Yu and Gao 2021, Wang *et al*. 2022, 2024), with one pro-inflammatory report in mouse macrophages (Li *et al*. 2024). Against that, SUPT16H loss de-represses interferon transcription in multiple cell types (Zhou *et al*. 2022) and FACT levels fall as fibroblasts senesce (Safina *et al*. 2013). To our knowledge, neither SERPINE1 nor F3 has previously been connected to FACT in any system and depletion of a FACT subunit has not been related in human fibroblasts to angiogenesis-annotated genes. We speculate that FACT restrains a latent programme at the promoters carrying the largest chaperone load, a local form of the barrier the source study inferred and of its role as a guardian of chromatin integrity (Jeronimo and Robert 2022), with partial depletion producing there the nucleosome loss reported elsewhere (Mylonas and Tessarz 2018, Goswami *et al*. 2022). We present the module as a case-study output of the framework, not as a validated mechanism.

Our analysis has limitations. The accessibility effect sizes are small, so peak callers, normalisation strategies and annotation versions can shift the ranking of promoters near the significance threshold (Gontarz *et al*. 2020, Reske, Wilson, and Chandler 2020). Moreover, we used the RNA-seq data as provided and could not apply the same quality controls to that layer, and the layers derive from separate experiments rather than identical cells. TERT warrants caution: hiF-T fibroblasts were immortalised with a constitutive hTERT transgene (Cacchiarelli *et al*. 2015) and TERT is undetectable in cultured fibroblasts (Aguet *et al*. 2020), so its transcript measurement cannot be separated from the transgene, although its occupancy and accessibility signals are endogenous. Because FACT depletion creates subtle accessibility changes in very few promoters, the gene-ontology signal, while reproducible, rests on two genes per term and three for angiogenesis, and is therefore not conclusive. In addition, the subunit perturbation reflected by these data is partial, whereas acute or complete removal destabilises promoter chromatin (Klein *et al*. 2023, Žumer *et al*. 2024), global accessibility is substantially unaltered in supt16h-mutant zebrafish (Espanola *et al*. 2020), so the preserved accessibility seen here is regime-dependent, and these data cannot distinguish genuine buffering from a knockdown below threshold, which may mimic curaxin-induced trapping of FACT on chromatin rather than its removal (Gasparian *et al*. 2011, Nesher *et al*. 2018). No protein, secretion or functional measurements were performed, so an angiogenic or secretory phenotype is not demonstrated, and the benchmark is a single dataset spanning all three layers and a bidirectional response. Future work includes multi-dataset benchmarking with wall-time and memory profiling, extension to other chromatin regulators and cell types, and ideally single-cell and long-read data. The 13-locus signature identified here, including the six loci responding in all three layers, constitutes a concrete hypothesis for follow-up testing.

Pyntegrate is a scalable, open-source Python framework that integrates RNA-seq, ChIP-seq and ATAC-seq data through a single API backed by memory-mapped, parallelised interval matrices. On a demanding published benchmark it reproduced every principal observation of the original study and, with one additional integration call, exposed a small, coherent, previously unreported response module. By collapsing the distance between raw public data and publication-ready cross-omic figures, the framework lowers the barrier to multi-omic exploration and shortens the path to testable hypotheses.

## Availability and implementation.

Pyntegrate is written in Python (>=3.11) and is freely available at https://github.com/Molecular-Oncology-Group-UFV/Pyntegrate; an archived release is available at FigShare doi: 10.6084/m9.figshare.34480005

---

**Supplementary Figure S1.**
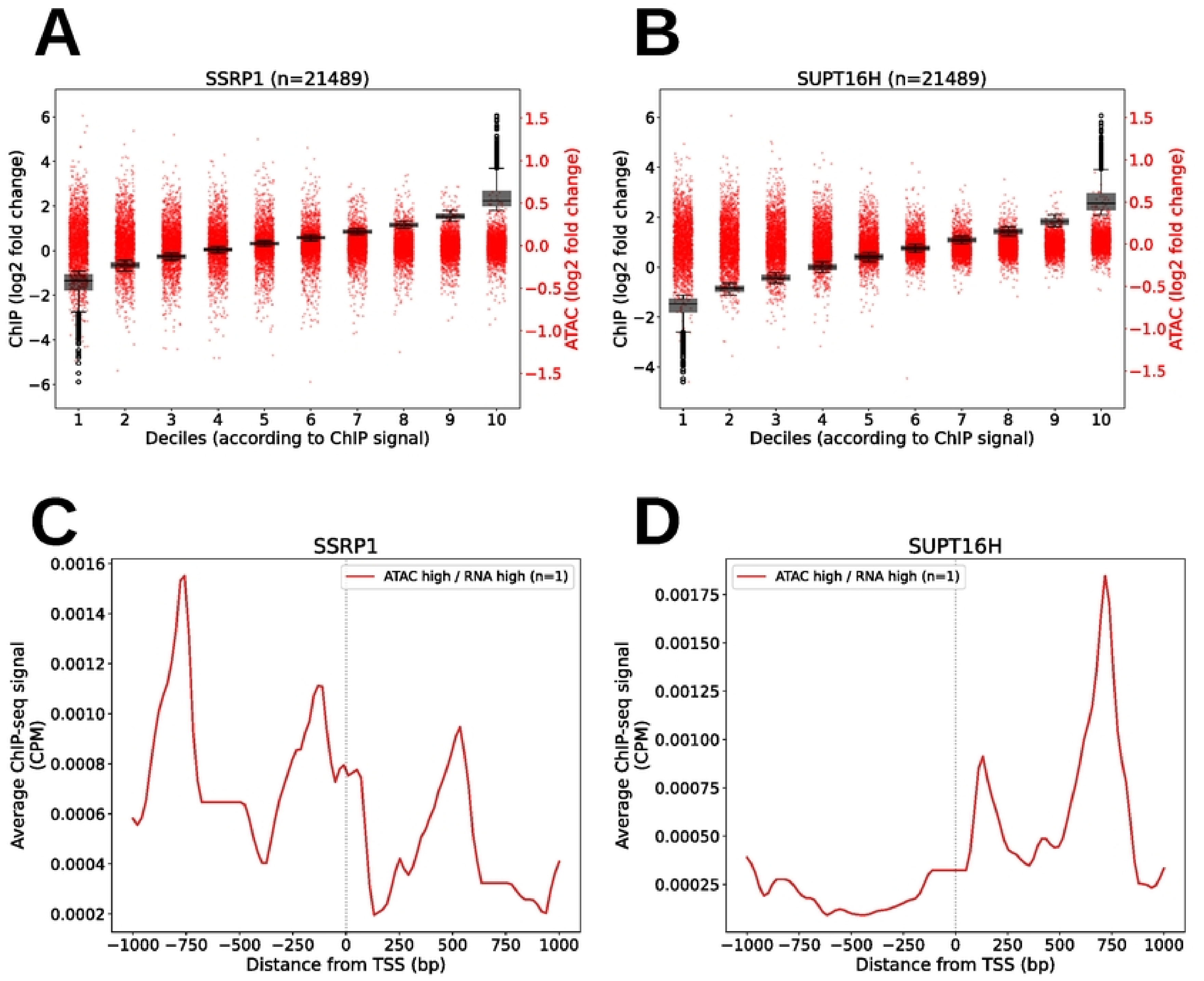
Accessibility response by occupancy decile and joint ATAC/RNA categories. (A, B) Decile plots of ChIP log2 fold change (box, left axis) and ATAC log2 fold change (scatter, right axis) across deciles of ChIP signal for SSRP1 (A) and SUPT16H (B) (n = 21,489 genes). (C, D) Category-stratified ChIP-seq meta-profiles for promoters with a simultaneous ATAC-seq and RNA-seq change (log2 fold-change threshold of 1) after SSRP1 (C; IDI2-AS1) and SUPT16H (D; GS1-600G8.5/LINC02154) depletion, n = 1 each.

**Supplementary Figure S2.**
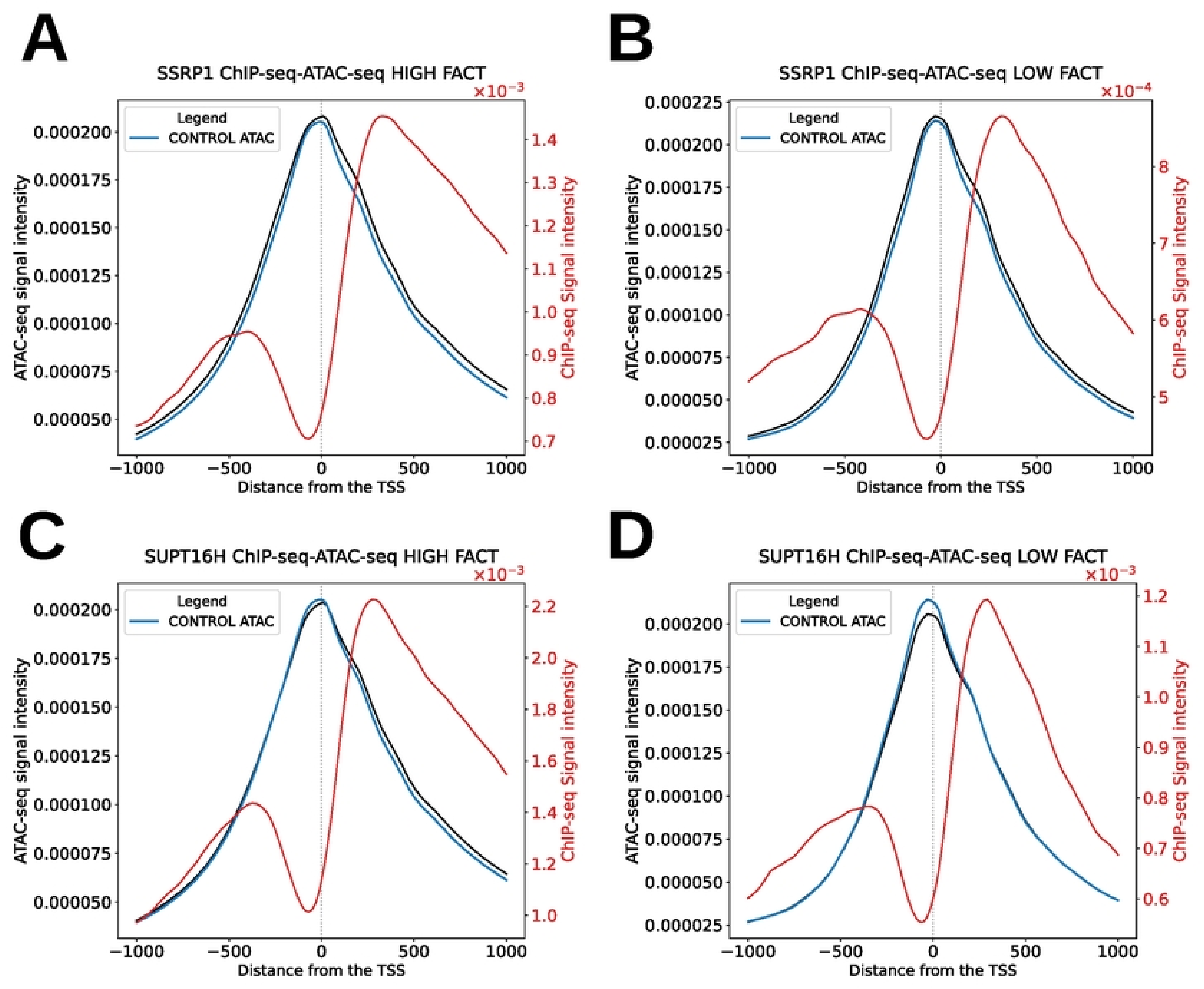
Dual-axis ChIP/ATAC meta-profiles by FACT class. (A-D) ATAC-seq accessibility (left axis; depleted and matched control tracks shown for comparison) and FACT ChIP-seq signal intensity (red, right axis) around the TSS (±1 kb) of FACT-high and FACT-low promoters. SSRP1 FACT-high (A), SSRP1 FACT-low (B), SUPT16H FACT-high (C) and SUPT16H FACT-low (D).

## Tables

**Supplementary Table S1. Source data for SSRP1 depletion significance circos plots (Figure 5D).** Table contains per-omic -log10(FDR) values across RNA-seq, ATAC-seq, and ChIP-seq tracks for the six shared response genes (SERPINE1, F3, CYR61, TERT, RPSAP52, and NEAT1) and other promoters with at least two significant omic changes, where a significant change (+) is defined as -log10(FDR) > 1, and no change is denoted as (0).

**Supplementary Table S2. Source data for SUPT16H depletion significance circos plots (Figure 5E).** Table contains per-omic -log10(FDR) values across RNA-seq, ATAC-seq, and ChIP-seq tracks for the six shared response genes (SERPINE1, F3, CYR61, TERT, RPSAP52, and NEAT1) and other promoters with at least two significant omic changes, where a significant change (+) is defined as -log10(FDR) > 1, and no change is denoted as (0).

**Supplementary Table S3. SSRP1 depletion magnitude changes changes circos plots (Figure 5F).** Per omic data for the six shared response genes and promoters having at least two omic changes (log2 fold change > 1 scored as + omic change, log2 fold change < −1 as − omic change, no omic change (o) otherwise).

**Supplementary Table S4. SUPT16H depletion magnitude changes circos plots (Figure 5G).** Per omic data for the six shared response genes and promoters having at least two omic changes (log2 fold change > 1 scored as + omic change, log2 fold change < −1 as − omic change, no omic change (o) otherwise).

## Declarations

## Acknowledgements

We thank the authors of the original study for making their data publicly available.

## Author contributions

S.G.M. and G.F.V.-A. designed and implemented the Pyntegrate library and generated the visualizations. J.Á.-B. contributed to the nf-core/atacseq re-processing and gene-level integration scripts. S.G.M. contributed to data curation and figure annotation. J.Á.-B. and V.J.S.-A.L. designed and supervised the study and obtained funding. All authors contributed to manuscript writing and approved the final version.

## Data availability

All datasets are available from GEO (GSE98758).

## Software availability

Pyntegrate is available at https://github.com/Molecular-Oncology-Group-UFV/Pyntegrate, and the archived release is available on FigShare (doi: 10.6084/m9.figshare.34480005). The software runs on any operating system, is written in Python (>= 3.11), and requires NumPy, pandas, matplotlib, scipy, pysam, pyBigWig and gffutils. It is released under MIT license. Source code and the notebooks used to generate the figures of this manuscript are available at the project repository.

